# *P-*element transposons co-opt the host-encoded protein Bruno1 to promote transposition in the *Drosophila* female germline

**DOI:** 10.64898/2026.12.19.775432

**Authors:** Erin S. Kelleher, Natalie Copeland, Maria Spletter, Modupeola Bolaji

## Abstract

Transposable elements (TEs) are obligate genetic parasites that rely on host cells for their survival and propagation. While much is known about the negative regulatory machinery that hosts employ to repress TE transcription and transposition, the host factors that positively regulate TEs and ensure their persistence in the genome are largely unknown. Here we show that *bruno1* is a host-encoded gene that is required for the mobilization of *P-*element DNA transposons in *Drosophila melanogaster*. *bruno1* encodes an RNA binding protein, whose evolved function in oogenesis is to establish precise translational control of various target mRNAs. We show that *P-*element excision events are highly dependent on *bruno1* and that the abundance and localization of *P-*element encoded transcripts are similarly dependent on *bruno1* dosage. We further show that *P-*element transcripts contain Bruno1 binding sites and co-occur with Bruno1 in the female germline cytoplasm. Collectively our data suggest that *P-*element transcripts have co-opted Bruno1 to ensure precisely timed production of transposase protein in germline cells. We therefore document the first known host-encoded positive regulator of a DNA transposon. Our observations are additionally significant because we previously demonstrated that *bruno1* harbors genetic modifiers of hybrid dysgenesis, a sterility caused by *P-*element transposition.

## INTRODUCTION

Transposable elements are obligate genetic parasites that impose major fitness effects on their host genome. These fitness effects reflect individual TE insertions that are deleterious because they disrupt gene function [1–3], and pose a liability for additional structural mutations through participating in ectopic recombination [4–7]. Transposition itself is also deleterious to the host, because it results in double-stranded breaks (DSBs), which in large numbers lead to genome instability and cell death [8,9]. These fitness costs drive a genetic conflict between TEs and their host genomes, in which TEs experience selection to transpose with ever greater efficiency, while hosts experience selection to reduce and mitigate the harmful effects of TEs [reviewed in 10].

A major mechanism whereby hosts reduce the harmful effects of TEs is through small RNA mediated silencing [reviewed in 11,12]. Throughout eukaryotes, TE-derived small RNAs guide the transcriptional, post-transcriptional and translational silencing of TE derived transcripts. These pathways evolve rapidly and adaptively both in terms of the TE derived-guide RNAs that target silencing [13–15], and the host proteins that enact silencing [16,reviewed in 17], thereby defending the host genome in the face of a dynamic pool of TE families. However, adaptive defense is only one facet of the interaction between hosts and TEs. Because TEs are obligate genomic parasites, they must rely on their hosts to provide machinery for the transcription, localization and translation of TE transcripts in order to transpose [reviewed in 18]. Elegant examples of this form of positive regulation of the TE by the host has been demonstrated for various retrotransposons, whose transcripts must localize to host germline nuclei in order to generate novel insertions [19,20].

The impact of host-positive regulation of TE transcripts is likely to be particularly significant following the horizontal transfer of a TE family into a frontier host. Horizontal TE transfer (HTT) happens recurrently across the tree of life, often between distantly related hosts [21–23]. Following HTT there are no guide RNAs to target the invading TE for silencing in the frontier host. Hence, the compatibility of the TE with host transcriptional and translational machinery will be paramount in determining whether the TE undergoes a transpositional burst and secures its position in the genome, or is lost by genetic drift due to a low transposition rate [24]. However, host positive regulators of TEs are often unknown because they do not occur in a regulatory pathway that is designated for TEs. Rather TEs must co-opt host cellular machinery whose primary function is to regulate endogenous targets. Additionally, the effect of host positive regulators is difficult to detect and quantify, because small RNA mediated regulation evolves rapidly, and masks the effect of host co-factors [13,25].

The *P-*element invasion into *Drosophila melanogaster*, which occurred in the mid 20th century, provides an opportunity to study such an invasion event [26]. *P-*elements were introduced into the *D. melanogaster* genome via horizontal transfer from its distantly related relative, *D. willistoni [27]*. Wild-type strains of *D. melanogaster* collected before the invasion do not contain *P-*elements or repress their transposition through maternally transmitted small RNAs (M strains [28,29]). Hence the unrepressed transposition of *P-*elements can be studied in the F1 offspring of M strain mothers that are mated with fathers from strains that were collected after the invasion and contain abundant *P*-element copies (P strains, Figure 1A). F1 offspring of these crosses fail to repress *P-*element transposition, and as a result exhibit a sterility syndrome known as hybrid dysgenesis [30,31].

**Figure 1.**
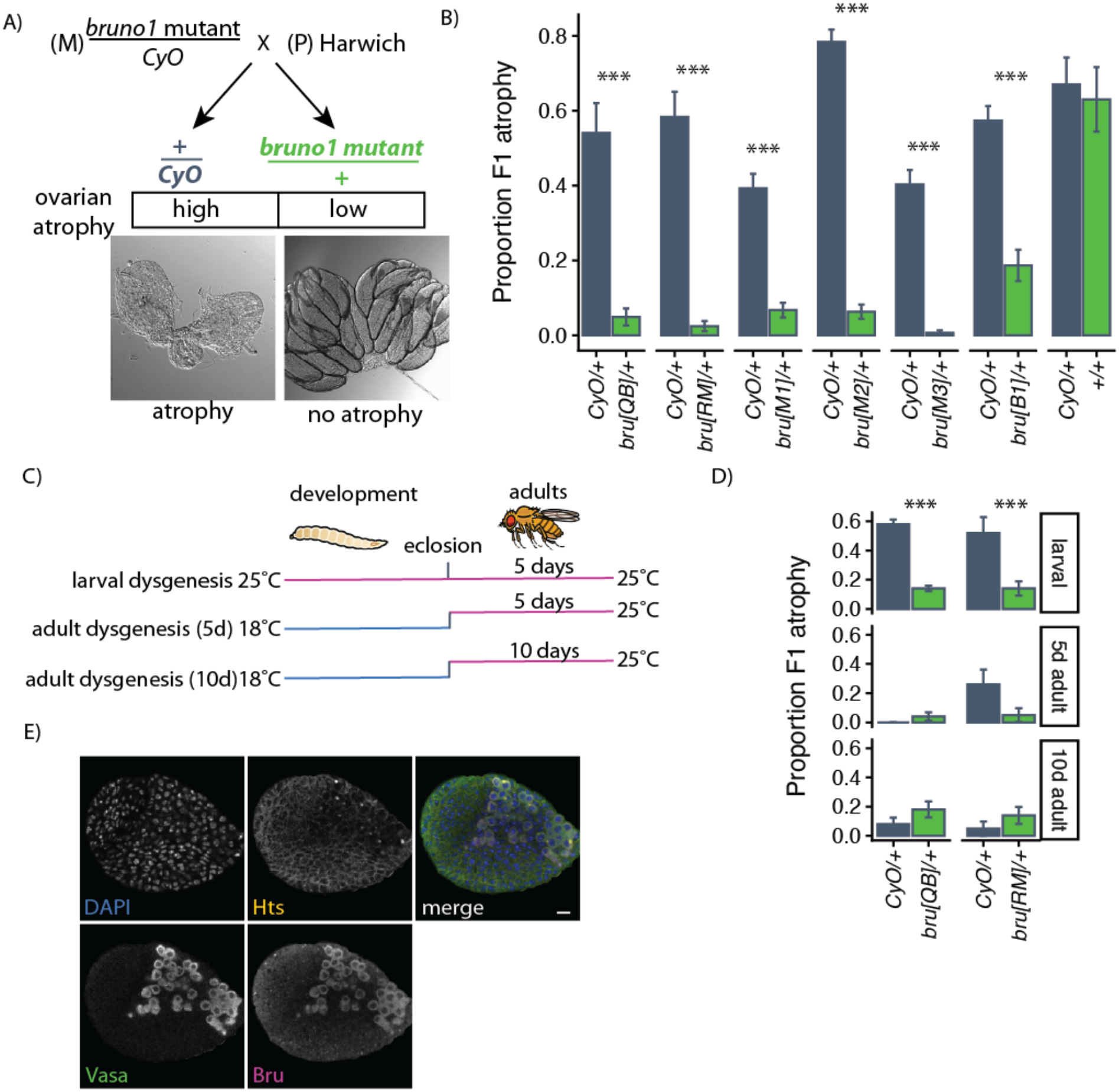
*bruno1* is required for dysgenic germ cell loss in larval ovaries. A) Crossing scheme for determining zygotic effects of heterozygosity for *bruno1* mutations. Representative images of atrophied and non-atrophied ovaries are from [X], reublished here in an unmodified form under CC BY 4.0 https://creativecommons.Org/licenses/by/4.0/. B) Proportion of F1 ovarian atrophy in dysgenic F1 females from crossing scheme in panel A. Heterozygous *bruno-1* offspring are compared their balancer control siblings. C) Temperature shift regime to delay the onset ofF1 dysgenic sterility until the adult stage. D) Proportion of F1 dysgenic ovarian atrophy for offspring among flies reared in the temperature shift regimes in panel C. E) Bruno is expressed in Vasa-positive PGCs of the larval female gonad. Statistical significance is based on *X*^2^ tests. *** denote P < 0.001,** denotes P < 0.01. Cartoons in panel C are from the Database Cener for the Life Sciences [43–44],

We previously took advantage of recombinant inbred lines derived from a multiparental panel of M strains to localize regions of the genome that modulate hybrid dysgenesis [25,32]. Such regions are expected to contain genes required for positive regulation of *P-*elements, or DNA damage response factors that determine cellular responses to transposition. In one study, we isolated a strong QTL peak surrounding the host gene *bruno1 [25]*, which encodes an RNA binding protein that has diverse roles in translational regulation during oogenesis [33–35]. We further discovered that *bruno1* is required for dysgenic sterility, however, the specific mechanism whereby *bruno1* promotes dysgenic sterility remained unknown [25].

In this paper we investigate the relationship between *bruno1* function and hybrid dysgenesis. We show that *bruno1* increases dysgenic germ cell death in both the larvae and adult stages, and that this is associated with increased *P-*element excision. We further show that *P-*element transcripts are likely direct regulatory targets of Bruno1, as they contain multiple Bruno1 binding sites, co-occur with Bruno1, and their abundance and splicing patterns in the adult female germline are altered in *bruno1* heterozygotes. We propose that Bruno1 protein is co-opted by *P-*element transcripts in larval and adult ovaries to ensure the translation of transposase protein and ultimately DNA transposition. To our knowledge, Bruno1 represents the first known host-encoded positive regulator of a DNA transposon, and the only case where there is host genetic variation in a positive regulator.

## RESULTS

### Bruno1 is expressed in larval ovaries and is required for adult ovarian atrophy

Dysgenic sterility is a syndrome of traits resulting from *P-*element transposition, including mutation, recombination, non-disjunction and germ cell loss [30]. Female germ cell loss in particular is easy to quantify, because in the extreme case, the adult female ovary is atrophied with no germline cells [9,36,37]. We previously observed that *bruno1* function is zygotically required for *P-*element induced dysgenic ovarian atrophy using classic EMS induced mutations (*bru[QB]* and *bru[RM]*) and deficiency stocks [25]. We first confirmed this result with a larger panel of *bruno1* alleles (Figure 1A,B), including alleles that delete multiple constitutively spliced *bruno1* exons (*bru[M1]* [38] and *bru[B1]*), and hypomorphs that cause premature stop codons (*bru[M2]* and *bru[M3]* [39,40]. These effects are dominant, since *bruno1* heterozygotes exhibit a dramatically reduced incidence of dysgenic ovarian atrophy when compared to their wild-type siblings (*+/CyO*), as well as heterozygotes inheriting the wild-type progenitor chromosome of *bru[B1]* (*+/+*). These dominance effects are unusual, since *bruno1* is haplo-sufficient for its known functions in adult oogenesis [41].

Dysgenic ovarian atrophy is an adult phenotype, however, dysgenic germ cell loss begins in the larval gonad [31,37,42–44]. We therefore wondered whether *bruno1* could be required for larval dysgenic germ cell loss, because *bruno1* has no known function in larval ovaries. To address this, we took advantage of the temperature-dependence of dysgenic germ cell loss (Figure 1C). At 18℃ *P-*element transposition rates are low and dysgenic germ cells are maintained, whereas at 25℃ transposition rates are high and germ cells are lost [Figure 1C 30,Figure 1C 31,45]. Therefore, by rearing larvae at 18℃ and then shifting them to 25℃ as adults, larval dysgenesis can be suppressed and factors required for germ cell loss in the adult stage can be isolated [31].

We compared the effects of *bruno1* mutations between dysgenic females reared at 25℃ throughout development, to those that were temperature shifted to 25℃ after eclosion (Figure 1C,D). We observed that adult ovarian atrophy is suppressed in temperature-shifted females, regardless of their genotype (Figure 1D). Therefore, *bruno1* and high temperature during larval development are both required to produce dysgenic ovarian atrophy. We further observed that Bruno1 is specifically expressed in wild-type primordial germ cells (PGCs) within the larval ovary (Figure 1E). These findings implicate *bruno1* in larval dysgenic germ cell loss.

### *bruno1* is required for dysgenic germ cell death in adult germaria

Although dysgenic females that develop at 18℃ avoid the extreme phenotype of complete ovarian atrophy (Figure 1D), they still exhibit a high rate of germ-cell apoptosis when shifted to 25℃ [31]. These apoptoses specifically occur during the early mitotic divisions of oogenesis, contemporaneously with *P-*element transposition [31,46]. Therefore, we wondered whether germ cell death in temperature-shifted adult females was also dependent on *bruno1.* To address this, we quantified cell death using lysotracker, and compared between *bru[QB]/+* females and their *CyO/+* balancer siblings. We specifically focused on germaria, where mitotically dividing germ cells are housed and apoptosis occurs [47].Consistent with a role for *bruno1* in dysgenic germ cell death in adult females, we observed that *bru[QB]/+* heterozygotes were significantly less likely than their balancer siblings to exhibit apoptotic germline cells within their germaria (Figure 2A-C).

**Figure 2.**
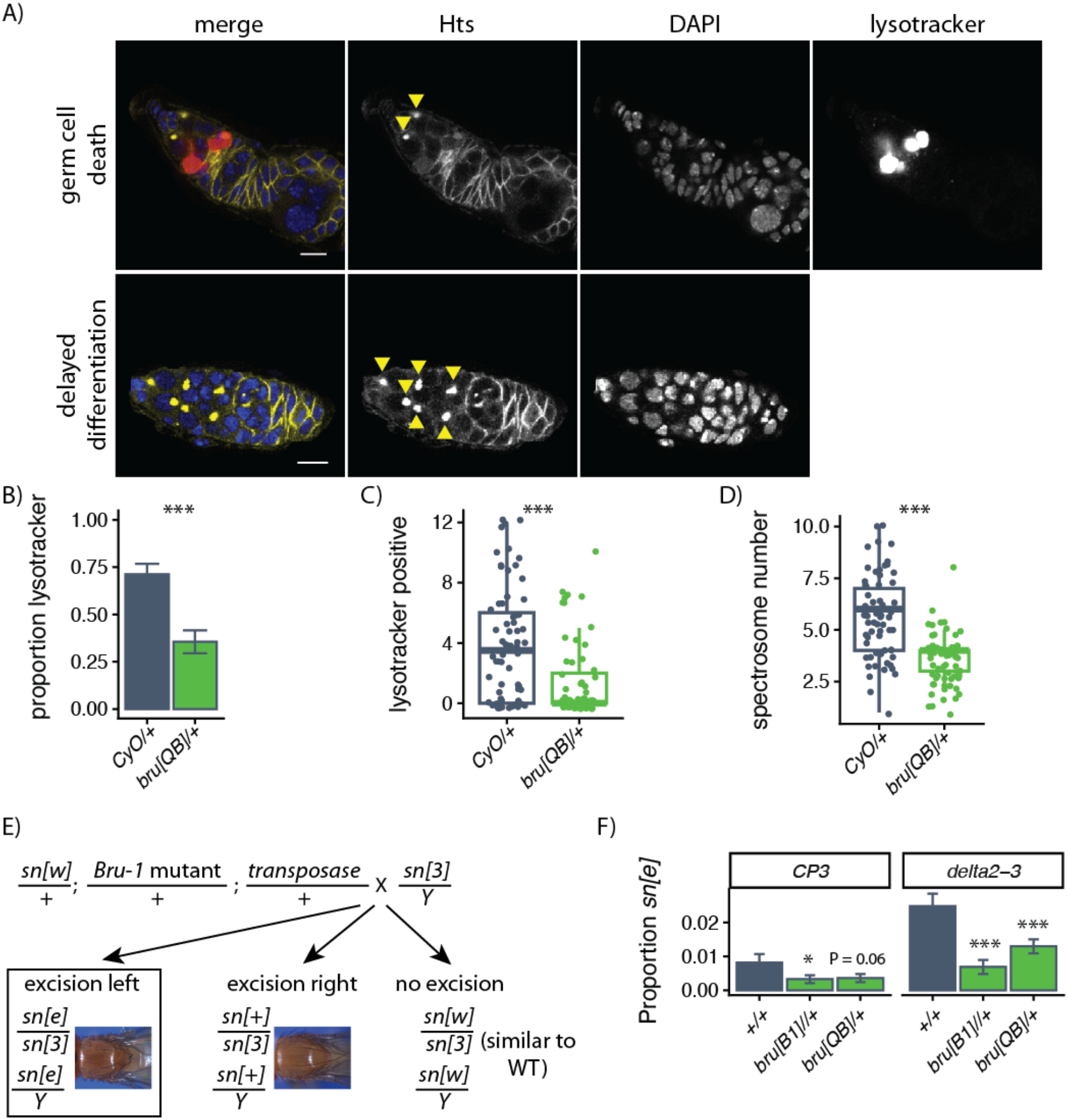
*bruno1* is required for dysgenic germ cell loss in adult germaria. A) Germline cells in a dysgenic *CyO]/+* female germaria show two indicators of DNA damage: cell death and delayed differentiation. Cell death is deteched by lysotracker staining (top panel) and delayed differentiation is indicated by the number of spectrosome positive cells in germaria (bottom panel). B-D) Proportion of germaria containing lysotracker positive cells (B), number of lysotracker positive cells per germaria (C), and number of spectrosome positive cells (D are compared between germaria of *bru[QB]/+* dysgenic offspring and their *CyO]/+* siblings. E) Crossing scheme to quantify *P*-element excision events in *bruno* heterozygous females and wild-type controls. Excision of the left-hand element in the *sn[w]* allele produce a *sn[e]* allele and offspring exhibit an easy to score, strong *singed* phenotype. Control crosses that were wild type for *bruno* were also performed. F) Proportion of offspring from *bruno1* heterozygous or wild-type females that were *sn[e].* N =1300-3000 offspring. Statistical significance in B and F is based on *X^2^* tests, in C and D is based on permutation tests. *** denotes P < 0.001,** denotes P < 0.01.

In addition to apoptosis, double-strand DNA breaks in the mitotic germline causes a delay in germ cell differentiation [48]. This delay is signaled by an accumulation of cells with circular spectrosomes, a structure characteristic of germ line stem cells and their cystoblast daughter cells. Wild type germaria will contain 2-3 spectrosome positive cells (2 germline stem cells and a cystoblast), whereas germaria housing damaged germline cells will contain more spectrosome positive cells [48]. We observed that dysgenic *CyO/+* germaria had ∼6 spectrosome positive cells on average, indicative of delayed differentiation. We further observed that *bru[QB]/+* heterozygotes exhibited a dramatic suppression in the number of spectrosome positive cells in germaria (Figure 2A,D). Together these results suggest that *bruno1* function increases DNA damage in dysgenic germline cells. A simple explanation for this increased DNA damage is that *bruno1* acts as a positive regulator of *P-*element transposition.

### *bruno1* is required for *P-*element excision

To examine *bruno1’*s role in *P-*element transposition, we took advantage of the *sn[w]* hypermutability assay, which quantifies *P-*element germline excision rates based on a scorable phenotype that is observed in offspring [49]. This assay relies on a hypomorphic allele of the *singed* locus, *singed-weak* (*sn[w]*), which affects the development of bristles in the adult thorax. *sn[w] is* caused by two head-to-head non-autonomous *P-*element insertions [50,51]. When the left-hand insertion is excised by *P-*transposase, the remaining insertion produces an extreme singed phenotype in hemizygous males (*sn[e]/+*) or transheterozygous females (*sn[e]/sn[3],* Figure 2E). Hence, the frequency of *sn[e]* offspring from a *sn[w]* parent is directly proportional to the *P-*element excision rate in the parent’s germline.

Consistent with a role for *bruno1* in *P-element* mobilization, *bruno1* heterozygous females (*bru[QB]/+* and *bru[B1]/+*) showed a significant decrease in hypermutability to *sn[e]* when compared to wild-type females (Figure 2F). These results were consistent in two different experiments utilizing two different sources of *P-*transposase for excision: a complete *P-*element transcript *CP3*, including all introns [52], and *Δ2-3,* a *P-*element deletion derivative in which the third intron (IVS3) has been removed. Excision rates are higher overall with *Δ2-3* as a transposase, owing to the absence of a need to splice IVS3. These data strongly suggest that *bruno1* is required for *P-*element excision.

### *P-*element transcripts contain Bruno1 binding sites

Given that Bruno1 is an RNA binding protein, and that *P-*elements are DNA transposons that do not mobilize through an RNA intermediate, it is unlikely that Bruno1 is directly involved in *P-*element transposition. Bruno1 is more likely to regulate the *P-*element derived transcripts that encode P transposase, the enzyme that catalyzes transposition [53]. *P-*elements contain a single gene that is alternatively-spliced (Figure 3A). The fully spliced transcript encodes P-transposase and is produced only in germline cells. The alternative transcript is produced in both germline and somatic cells and retains the third intron (IVS3). This second transcript codes for a protein referred to as P-repressor, because it competes with transposase for binding to *P-*element terminal inverted repeats, thereby decreasing transcription and transposition rates [54]. Consistent with Bruno1 regulation, both *P-*element transcripts contain numerous predicted Bruno1 binding sites throughout the length of the transcript (Figure 3A). Interestingly, the IVS3 intron contains a large cluster of predicted Bruno1 binding sites, and so the repressor encoding transcript contains more binding sites overall (33 sites) than the transposase encoding transcript (21 sites).

**Figure 3.**
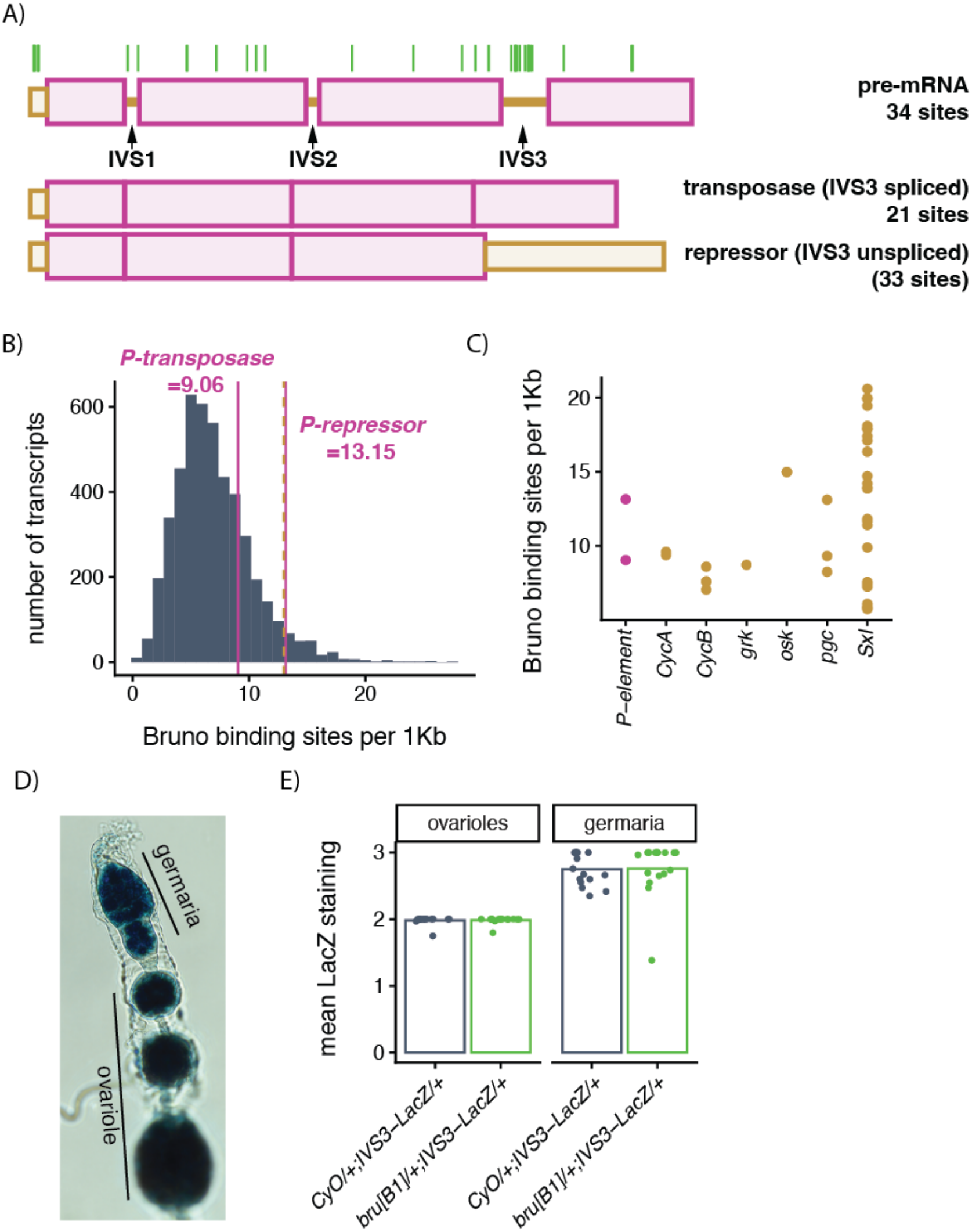
P-elements are potential Bruno1 targets. A) Predicted Bruno1 binding sites within *P*-element pre-mRNA are shown, as well as two alternative mature transcripts. IVS3 is an inefficiently spliced intron that is retained in transcripts that code for Repressor protein, but not in transcripts that code for Transposase. B) The density of Bruno1 binding sites per 1 Kb transcripts is compared between both *P*-element transcripts and all mRNA ranging from 2200-300 nt (median ∼2.5 Kb). Beige line indicates the 95%. C) The density of Bru1 binding sites is compared between *P*-element transcripts and those of known Bruno target transcripts expressed in germaria. D) representative image of strong lacZ staining in a *(CyO/+)* germaria (score = 3) and the rest of the ovariole (score = 2). E) LacZ staining scores are compared between *bru[B1]/+* and *CyO/+* siblings. Scores range from 0-2 and 0-3 for germaria and ovarioles respectively, as descibed in Hadjipanteli et. al. [X]. There is no significant difference between the two genotypes.

The mere presence of predicted binding sites is not strong evidence that an RNA represents a true RBP target. RNA binding motifs, such as those recognized by the RNA Recognition Motifs (RRMs) in Bruno1, are typically quite short (∼8nt [55]), and are not rare or unique among genomic transcripts [56]. One factor that is proposed to distinguish true targets from background transcripts is the density of binding sites, as many RNA-binding proteins, including Bruno1, contain multiple RRMs (or other recognition motifs) and likely exhibit multivalent binding [57–59]. We therefore calculated the density of predicted Bruno1 binding motifs in *P*-element transcripts and compared these to transcripts of similar size in the *D. melanogaster* genome, as well as to known Bruno1 targets that are expressed in early oogenesis (Figure 3B,C). We observed that both *P-*element transcripts were well above average for the density of predicted Bruno1 binding sites, falling in the top 23rd (transposase encoding) and top 5th (repressor-encoding) percentile, respectively (Figure 3B). Furthermore, *P-*element transcripts contain a similar density of Bruno1 binding sites to known targets that are expressed in mitotic germline cells (Figure 3C).

### *bruno1* is not required for IVS3 splicing

The exceptional density of Bruno1 binding sites within the alternatively spliced intron IVS3, and the requirement that this intron is spliced to produce and transposase encoding transcript [53], implicates Bruno1 in IVS3 splicing. While Bruno1 is majorly known as a translational repressor during oogenesis, this same protein regulates alternative splicing in developing indirect flight muscle [40,60]. Hence, Bruno1 is involved in multiple post-transcriptional regulatory processes.

To address whether Bruno1 might be involved in IVS3 splicing, we took advantage of an IVS3 splicing reporter [61]. This reporter is expressed ubiquitously from an *hsp83* promoter and contains exonic sequences 5’ and 3’ to IVS3, which are fused in frame to *lacZ.* Therefore, LacZ protein is produced only if IVS3 is spliced. In wild-type ovaries, the fusion transgene exhibits dark staining in the nuclei of germline cells, but surrounding follicle cells are unstained due to IVS3 retention [61, Figure 3D]. This behavior is not altered in the germaria or developing egg chambers of *bru[B1]*/+ heterozygotes (Figure 3E), suggesting that *bruno1* is not required for IVS3 splicing. These results are consistent with our *P-*element excision assays, as *bruno1* was required for excision regardless of whether the transposase gene included IVS3 (*CP3*) or did not include IVS3 (*Δ2-3*, Figure 2F).

### *P-*element transcripts are stabilized in *bruno1* heterozygote germlines

RNA binding proteins like Bruno1 can impact steady state mRNA levels by stabilizing transcripts in a translationally silenced state, or by exposing them to translation and mRNA decay [reviewed in 62,63]. We therefore investigated whether *bruno1* function impacted the steady-state level of any *P-*element transcripts in adult ovaries via qRT-PCR with primers specific for different splicing events [32,42]. To avoid confounding effects of germ cell loss, dysgenic females were reared at 22℃, where ovarian atrophy is less severe [64]. We surprisingly observed that *P-*element transcripts overall are significantly more abundant in heterozygous dysgenic females when compared to balancer controls (Figure 4A). Furthermore, IVS3 spliced transcripts in particular, which are only produced in the germline [65], are dramatically increased in heterozygous mutants. These observations are not explained by an increased amount of germline tissue in *bruno1* heterozygotes, because two germline specific genes (*vasa* and *nanos*) are not increased. Hence, it appears that there is a germline accumulation of *P-*element transcripts in *bruno1* heterozygotes. We repeated these experiments with temperature shifted dysgenic females, where germ cell loss is induced at the adult stage (Figure 2). While the measurements are more variable between replicates, likely due to stochastic differences in germ cell loss under dysgenic conditions, they recapitulate the observation that *P-*element transcripts accumulate, especially IVS3 spliced transcripts (Figure S1).

**Figure 4.**
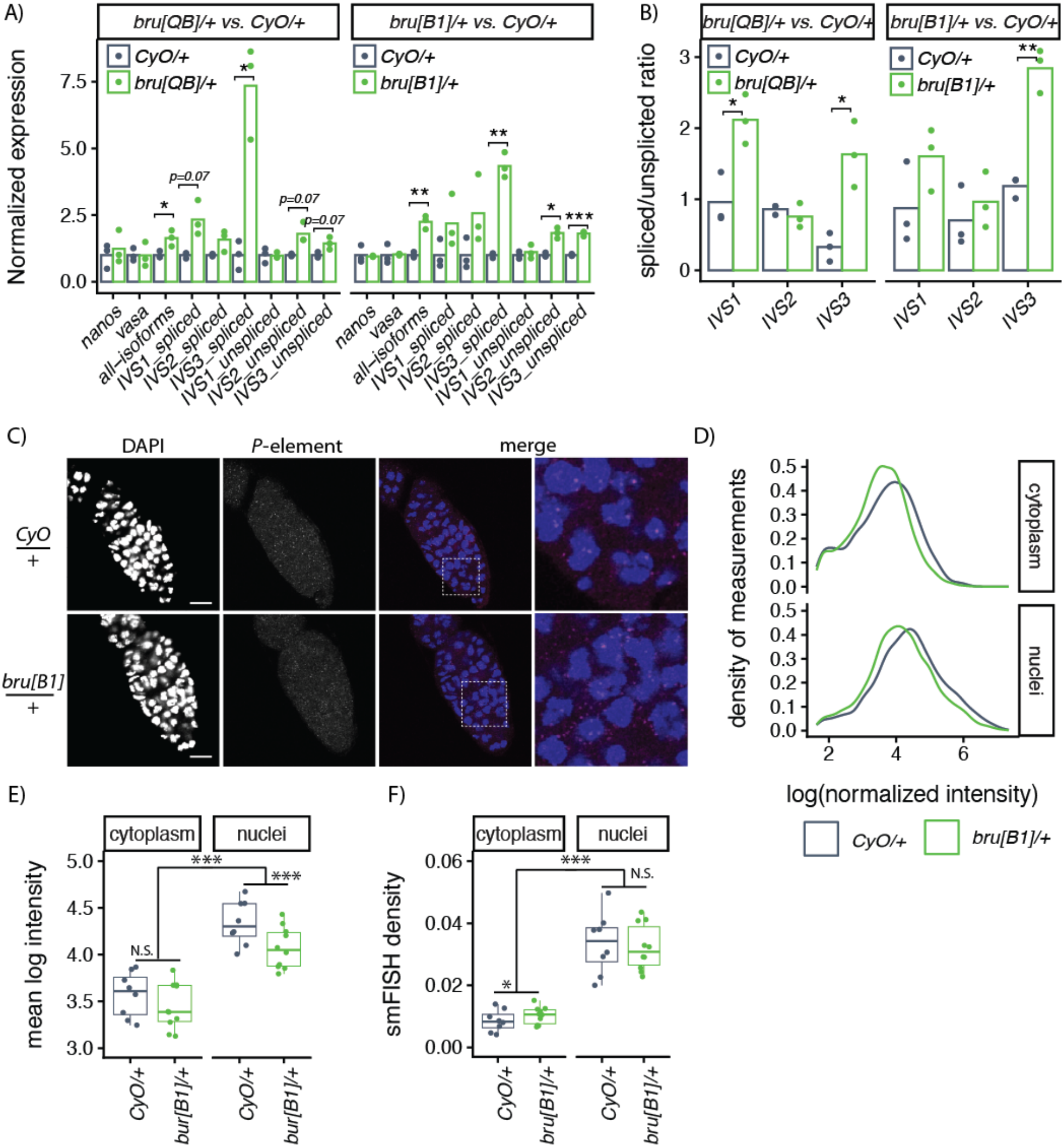
*P*-element transcripts accumulate in germaria of *bruno* heterozygotes. A) qRT-PCR of splicing events in P-element transcipts in dysgenic adult ovaries from bruno heterozygotes *(aret[QB]/+* or *bru[B1]/+)* compared to their balancer siblings (CyO/+). Crossing scheme is as in Figure 1A. Expression value of each transcricp is normalized to *rpl32* from the same biological sample as well as the mean expression in the *CyO/+.* B) Ratio of unspliced to spliced transcripts for each intron. Statistical significance in A and B was determined by Welch’s two sample *t*-tests. C) Representative images of *P*-element transcripts in dysgenic germaria of wild-type *(CyO/+)* and bruno heterozygous *(bru[B1]/+)* females. Zoomed portions are outline with dotted lines. D,E) Intensity and Density (F) of smFISH spots are compared between nuclear and cytoplasmic segments, and also between genotypes. Statistical testing comparing genotypes and cellular compartments was performed using a linear regression where sample was included as a random effect. *** denotes P < 0.001, ** denotes P < 0.01, * denotes P < 0.05, P < 0.01 are specified.

In addition to increased IVS3 splicing, we also noticed that unspliced IVS3 and IVS2 increased in *bruno1* heterozygotes (Figure 4A, Figure S1). This could reflect a change in splicing efficiency in the heterozygous mutants, or it could be that all *P-*element transcripts are similarly accumulated. To address this, we compared the ratio of spliced to unspliced transcripts in *bruno1* heterozygotes and *CyO/+* control siblings. We observed that while spliced IVS3 increases strongly in *bruno1* heterozygotes for both mutants in both experimental conditions, there is not a consistent splicing shift for any other intron (Figure 4B, S1B). This is consistent with germline accumulation of *P-*element transcripts in *bruno1* heterozygotes, and not a disruption of splicing.

To directly determine whether *P-*element transcripts are accumulated in germline cells in *bruno1* heterozygotes, we labelled *P-*element transcripts *in vivo* with single-molecule FISH (smFISH, Figure 4C). In both *bru[B1]/+* heterozygotes and *CyO/+* siblings there is a single peak in the distribution of fluorescent intensities of smFISH spots, which is smaller in the cytoplasm than in the nucleus (Figure 4D,E). This is commonly observed in smFISH experiments and is generally interpreted to reflect individual mRNAs in the cytoplasm, as compared to multiple transcripts in close proximity at a nuclear site of transcription [66,67]. Consistent with our qRT-PCR data, we observed a modest but significant increase in the density of *P-*element mRNA spots in the cytoplasm, but not the nuclei, of *bru[B1]/+* heterozygotes (Figure 4D). Our data suggest therefore that *P-*element transcripts are stabilized in the cytoplasm of germaria of *bru[B1]/+* dysgenic females, coincident with decreased cell death (Figure 2A-C).

Unexpectedly, we also noticed that the normalized intensity of nuclear *P-*element punctae is significantly lower in dysgenic *bru[B1]/+* heterozygotes as compared to dysgenic *CyO/+* controls (Figure 4E). By contrast, in the cytoplasm there is no difference in punctae size between the genotypes (Figure 4E). The biological significance of this size reduction is not clear. It could reflect a reduction in transcription rate or reduced aggregation of nuclear transcripts. The latter would be more consistent with Bruno1’s known function in forming RNP aggregates [68,69].

### Cytoplasmic Bruno1 protein and *P-*element mRNA co-occur in germaria

Stabilization of cytoplasmic *P-*element transcripts in *bruno1* heterozygotes, as well as the reduced size of nuclear foci, could reflect a direct physical interaction between Bruno1 protein and *P-*transcripts or an indirect interaction involving another Bruno1 target. If *P-*elements are true targets of Bruno1, they are expected to occur in close proximity to Bruno1 protein at least some of the time. Consistent with this model, we observe a consistent subpopulation of overlapping bright foci between these channels suggesting that a portion of *P-*element transcripts are in close proximity to Bruno1 (Figure 5A).

**Figure 5.**
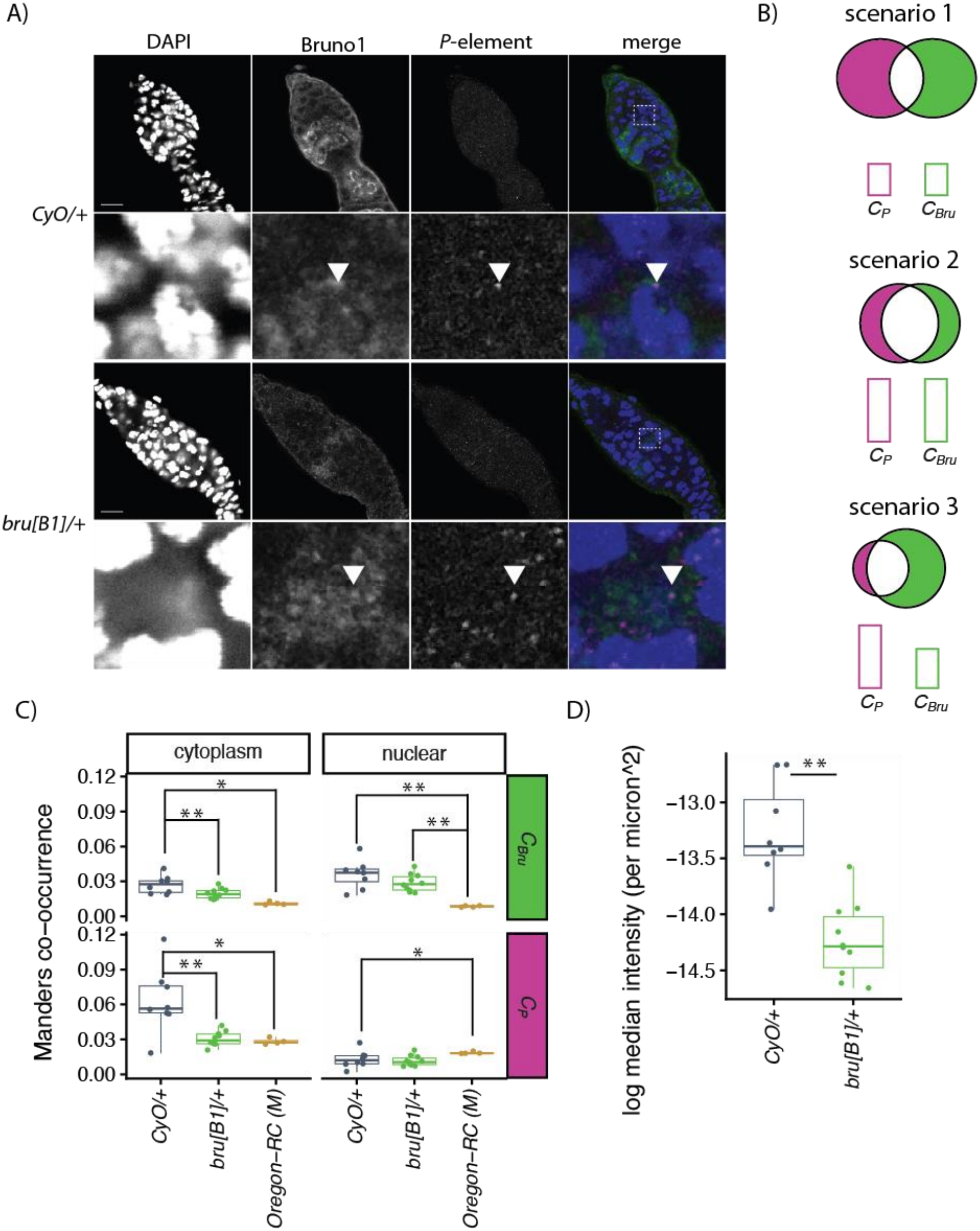
*P*-element transcript and Bruno1 protein co-occur in germaria. A) Representative images of *P*-element transcripts and Bruno1 protein in germaria. Enlarged panels (below) illustrate overlapping bright foci of Bruno1 and *P*-element. Scale bar is 10 microns. B) Diagrams of different signal overlap scenarios and calculated Manders split coefficients. C) Co-occurence between Bruno and *P*-element transcript is compared between genotypes. Only significant comparisons are indicated, all other comparisons are not significant. D) Log-transformed median intensity of Bruno is compared between genotypes. Statistical tests are two sample permutation tests. * denotes P < 0.5, ** denotes P < 0.001.

We quantified the co-occurrence of *P-*element transcripts and Bruno1 protein by calculating Manders’ split coefficients [70]. A single Manders’ coefficient estimates the proportion of positive pixels in one channel that overlap with positive pixels in a second channel. Hence we describe the co-occurrence of *P-*element mRNA signal and Bruno1 protein with two Manders’ coefficients, the proportion of *P-*element mRNA signal that occurs in the same pixel with Bruno1 protein (*C_P_*), and the proportion of Bruno1 protein signal that occurs in the same pixel with *P-*element mRNA (*C_Bru_*, Figure 5B). Split coefficients range from 0 to 1, with higher values reflecting more co-occurrence between signals (Figure 5B, scenario 1 vs scenario 2). When two signals occur in an equal proportion of pixels, their *C* values will be the same, however, when one signal occurs more commonly in the data, less common signal will have a higher value for *C* (Figure 5B, scenario 2 vs scenario 3).

We first attempted to evaluate whether there was biologically meaningful co-occurrence between *P-*element mRNA signal and Bruno1 protein in the nuclei or the cytoplasm of *CyO/+* dysgenic controls (Figure 5C). A challenge with interpreting Manders’ *C* values is that two fluorescent signals will randomly co-occur in the same pixel some fraction of the time by chance alone. We therefore compared our *CyO/+* dysgenic samples to negative controls in which there are no *P-*elements (*Oregon-RC*). In negative control samples, above threshold signal on the *P-*FISH channel is random background, which will co-occur randomly with Bruno1 protein. In the cytoplasm, median Mander’s *C_P_* values in *CyO/+* dysgenic germaria (*C_P_* = 0.057) are significantly higher than negative controls (*C_P_* = 0.025, Permutation test *P=* 0.043, Figure 5C). This reveals that co-occurrence between *P-*elements and Bruno1 protein is not random, because changes in the amount of *P-*element signal alone would not change the proportion of signal that co-occurs with a second channel (Figure 5B, scenario 2 vs scenario 3). Significant co-occurrence of *P-*elements and Bruno1 protein in the cytoplasm is consistent with a model in which they are direct targets of Bruno1. By contrast, in the nucleus, where *P-*element mRNA punctae are denser and brighter (Figure 4D-F), co-occurrence with Bruno1 does not differ significantly from negative controls (Permutation test *P=* 0.16, Figure 5C).

We next considered whether the reduced Bruno1 dosage in *bru[B1]/+* heterozygotes leads to reduced co-occurrence with *P-*transcript. We first compared the amount of Bruno1 protein between *bru[B1]/+* heterozygotes and *CyO/+* controls and confirmed that the signal intensity is reduced by more than half in the heterozygous mutant (*P =* 0.0028, Figure 5D). Hence, there is less Bruno1 protein available in heterozygous germaria to regulate target mRNA, including, potentially, *P-*element mRNA. We further observed that reduced Bruno1 protein in *bru[B1]*/+ heterozygotes leads to a significant reduction in both split coefficients (Figure 5C). Furthermore, median Manders’ *C_P_* values in *bru[B1]/+* dysgenic germaria (*C_P_* = 0.029) do not differ significantly from negative controls (*C_P_* = 0.025, Permutation test *P=* 0.488, Figure 5C). Therefore, when Bruno1 protein is reduced in heterozygotes, the co-occurrence between *P-*element transcripts and Bruno1 protein is no longer detectable. This suggests that when Bruno1 protein is less abundant, there is less available to regulate *P-*element mRNA.

## DISCUSSION

TEs are obligate intragenomic parasites that depend on transcriptional and translational regulators within the host cell in order to mobilize. However, these host-encoded positive regulators are understudied when compared to the negative regulation of TEs that is established by small RNAs [reviewed in 12]. While a few elegant examples of such positive regulators are known for some retrotransposons [19,20,71], to our knowledge *bruno1* represents the first known positive regulator of a DNA transposon. We previously showed that the *bruno1* genomic region of *D. melanogaster* is a major determinant of hybrid dysgenesis, a sterility syndrome that arises when *P-*element transposition is not repressed. Our observations here suggest that *bruno1* influences hybrid dysgenesis by promoting *P-*element excision. Furthermore, *bruno1* is unlikely to be directly involved in excision, but rather impacts transposition indirectly by regulating transposase-encoding mRNA.

The specific mechanism whereby Bruno1 regulates *P-*element excision is not yet elucidated. However, the major determinant of *P-*element excision is the availability of P transposase enzyme [52]. Therefore, reduced excision rates point to reduced transposase production. We propose that this reflects a role for Bruno1 protein in promoting the translation of *P-*element mRNA (Figure 6). The accumulation of *P-*element mRNA in Bruno1 heterozygotes is consistent with this model (Figure 4), because blocking translation can stabilize mRNA. Indeed, Bruno3, a paralog of Bruno1, promotes the translation and decay of *Actn* target transcripts, leading to opposing changes in mRNA and protein abundance when Bruno3 is over expressed [72]. While Bruno1 is best known as a translational repressor [33–35], in certain contexts it can act as a translational activator [69,73,74], as we propose it does for *P-*element transcripts. Occasional co-localization between Bruno1 and *P-*element transcript also supports this model (Figure 5), since translation occurs in the cytoplasm.

**Figure 6.**
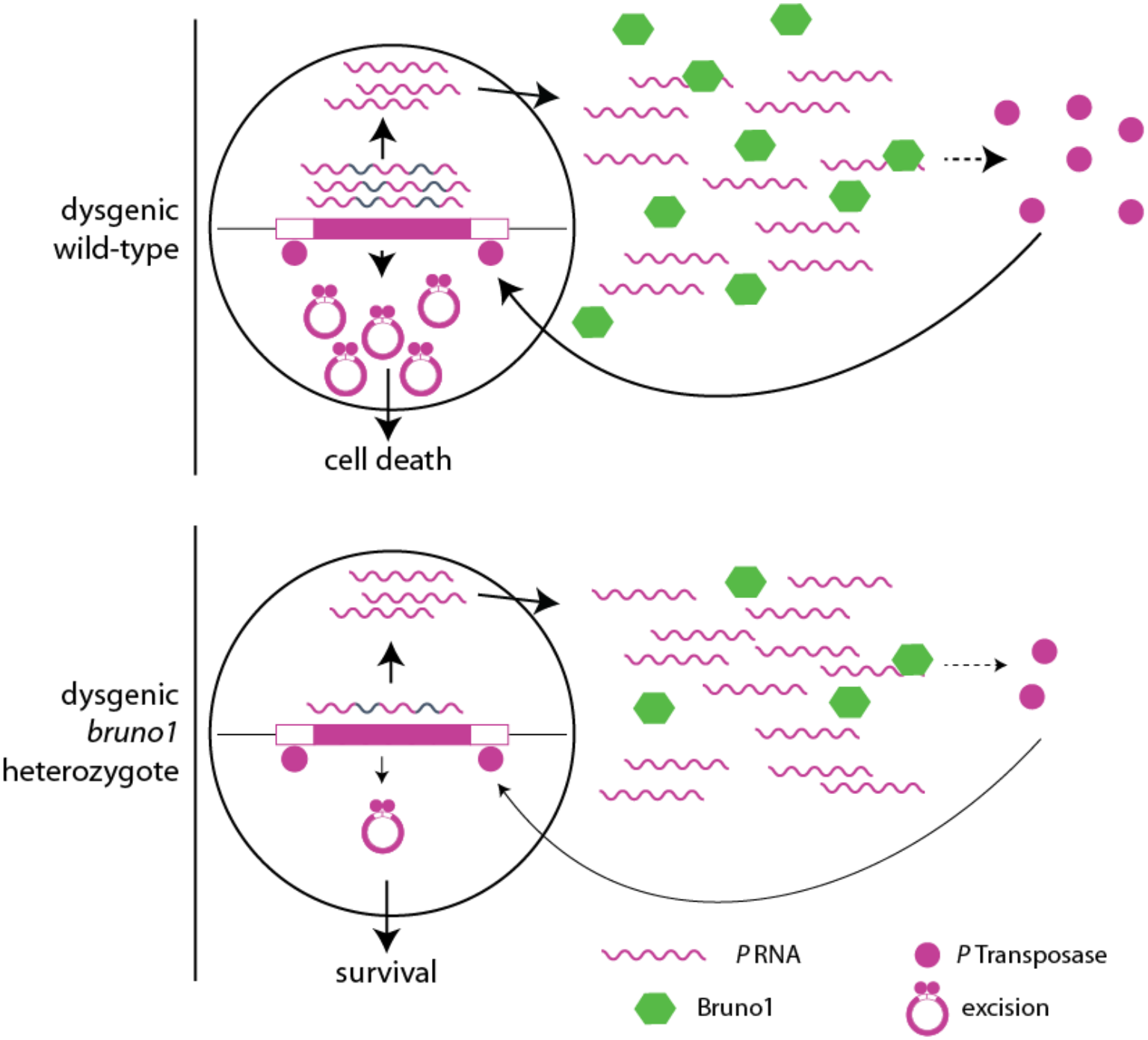
Proposed relationship between Bruno1 protein and hybrid dysgenesis. In dysgenic wild-type germlines (upper panel) *P*-element mRNA are transcribed and spliced in the nucleus, and exported in to the cytoplasm, where they occassionally co-occur with Bruno1 protein. A portion of mRNA are translated into Transposase protein, a process that we propose depends on Bruno1 interaction. Transposase protein enters the nucleus and promotes the excision of *P*-element insertions, which leads to germ cell death. In dysgenic *bruno1* heterozygotes (lower panel) *P*-element mRNA are transcribed and spliced in the nucleus, however, the nuclear signal of *P*-element transcripts is reduced. In the cytoplasm, less Bruno1 protein is available and its co-occurrence with *P*-element mRNA is reduced. We propose that this leads to reduced translation of P-transposase. Reduced transposase leads to reduced excision, which allows for germ cell survival.

In the developing indirect flight muscle of *D. melanogaster*, Bruno1 is a major regulator of alternative splicing [40,60]. Our data suggest that *bruno1* is not required for *P-*element splicing since spliced transcripts are not decreased in *bruno1* heterozygotes, and the ratio of spliced to unspliced transcripts is not altered except for IVS3. Furthermore, Bruno1 and *P-*element transcripts do not significantly co-occur in nuclei, where splicing occurs. Nevertheless, we did observe that nuclear *P-*element foci that contain nascent transcripts are smaller in dysgenic *bruno1* heterozygotes (Figure 4E). This could suggest that *bruno1* function impacts the organization or retention of *P-*element transcripts in nuclei (Figure 6).

It is notable that *bruno1’s* impacts on *P-*element transcripts and resulting hybrid dysgenesis reveal a strong dosage dependency, as phenotypes are penetrant in heterozygotes (Figure 1A). This supports a model where *P-*element transcripts are a minor target of Bruno1 protein and are regulated only when there is excess available Bruno1 (Figure 6). In *bruno1* heterozygotes there is no excess protein available, hence *P-*elements are not regulated. This is consistent with the biochemistry of Bruno1 protein and other RNA binding proteins, which bind promiscuously when overexpressed or in excess abundance [34,75]. Given that *P-*elements are recent invaders that likely compete with native targets for Bruno1 binding, and that Bruno1’s evolved function is not to regulate *P-*elements, it is not unexpected that Bruno’s regulation of *P-*element mRNA is not efficient.

We propose that Bruno1 is likely representative of an understudied collection of host cellular factors that determine the production and fates of TE transcripts. The existence of natural variation at the *bruno1* locus that impacts dysgenic sterility, likely through modulating transposition, provides an important window into what governs the dynamics of invasion into a frontier genome [25]. If host positive regulators are absent or rare, a newly invading TE may be “dead on arrival” due to an extraordinarily low transposition rate. Alternatively, standing genetic variation within the frontier host with respect to host cofactors, such as that which existed in *D. melanogaster* when *P-*elements invaded, could become targets of selection following invasion and contribute to the host adaptive response.

## MATERIALS AND METHODS

### *Drosophila* stocks

*bru[QB]* and *bru[RM]* are EMS mutants from Schüpbach and Weischaus [41], provided by Paul MacDonald. *bru[RM]* is caused by a premature stop codon at position 404 of predominant ovarian isoform Bruno1-PA [33]. *bru[M1]* is a deletion of *bruno1* exons 12-24, removing RRM2 *and* RRM3 [38]. *bru[M2]* and *bru[M3]* result from the insertion of a 3xP3 selectable marker containing a strong splicing acceptor and a premature stop codon upstream of exons 12 and 18 respectively, which exclude RRM3 and RRM (*bru[M2]* only) from the encoded protein [39,40]. *bru[B1]* is new to this publication and was made by replacing exons 12-14 (dm6 2L:12298550..12299451) with a CRIMIC cassette. This cassette contains a strong splice acceptor and premature stop codons and is marked with 3xP3-eGFP, similar to *bru[M2]* and *bru[M3].* However, it also contains *FRT* and *attP* sites that facilitate cassette removal and cassette exchange. All *bru1* alleles were maintained as a balanced stock over *CyO*. We further extracted the wild-type second chromosomes from *yw; +/+; nos-Cas9,* which was used to generate *bru[B1]*, as an additional wild-type control.

*P{ry+, hsp83-IVS3lacZ}, ry506/Sb,* was provided by Don Rio. *sn[w];ry506/CyO* and *H{CP3}* were obtained from Michael Simmons. *P{Δ2-3}* was provided by Jeff Sekelsky. *sn[w]* was moved into balanced *bru1* mutants and balancer controls through *w;CyO/Gla.* All stocks were maintained on standard cornmeal media.

### Dysgenic crosses

For all dysgenic crosses, *bruno1* mutant heterozygous females (balanced over *CyO*) were mated to Harwich males, a strain that contains abundant *P-*elements and is a strong inducer of hybrid dysgenesis [30,46,64]. For assays of dysgenic ovarian atrophy, flies were maintained at 25℃ throughout their lifecycle, or at 18℃ degrees until adult eclosion when they were switched to 25℃. Females were aged from 3-5 days, and then ovarian atrophy was evaluated with a squash prep to detect mature egg chambers [76]. Females lacking mature egg-chambers were scored as atrophied, whereas females with 1 or more egg chambers were scored as not-atrophied.

For lysotracker staining of cell death, females were maintained at 18℃ until 1 day post-eclosion, then shifted to 25℃ to induce dysgenic germ cell death. Ovaries were dissected and used for lysotracker and immunostaining. Dysgenic females used in qRT-PCR experiments were either maintained at 22℃ throughout development to avoid germ-cell loss, or exposed to the same temperature shift conditions as lysotracker stained females. Dysgenic females used for immuno-FISH were maintained at 22℃.

### *sn[w]* hypermutability assay

*sn[w]; bru[B1]/CyO, sn[w]; bru[QB]/CyO,* or *sn[w]; +/CyO* females were crossed with males bearing transposase sources including *w; +; Δ2-3Sb/TM6Hu* or *y[1] w[67c23]; H{w[+mC]=hsp-CP}3.* Female offspring combining *sn[w],* transposase source, and a *bruno1* mutant or wild-type control chromosome were then mated to *sn[3]* males and offspring were screened for the extreme singed phenotype. Extreme singed offspring (*sn[e]/sn[3]* or *sn[e]/IY*) have inherited a *sn[e]* allele resulting from an excision event in the maternal germline. Mutability was estimated from the proportion of extreme singed offspring among total offspring (N=1300-3000) from each female. Only offspring with an extreme single phenotype throughout their thorax were counted as excision offspring, because the *P{Δ2-3}* transgene will also produce zygotic somatic excisions when inherited from the mother.

Excision assays with *P{Δ2-3}* were performed at 22℃. Excision assays with *CP3* were maintained at 25℃ and heat shocked at 37℃ once daily for 40 minutes in a cabinet incubator [52]. We did not measure excision in *CyO* females because the presence of balancer chromosomes can increase non-disjunction rates, which produce *sn[3]/0* males that phenotypically look like excision offspring.

### IVS3 splicing reporter

*w; bru[B1]/CyO* females were crossed to *P[ry+, hsp83-IVS3lacZ], ry506/Sb* to obtain *bru[B1]/+;P{ry+, hsp83-IVS3lacZ}, ry506* females and *bru[B1]/+;P{ry+, hsp83-IVS3lacZ}, ry506.* LacZ staining of dissected ovaries and quantification of X-Gal staining in germaria and developing egg chambers was performed as in Hadjipanteli *et al.* [15]. Scores range from 0 to 3 for germaria and 0-2 for the rest of the ovariole, with 0 being no expression and 3 ( germaria) or 2 (ovariole) being the darkest blue staining. We use a broader range of scores for germaria because lacZ staining is typically more variable in this region [77].

### qRT-PCR

Dysgenic females were either maintained at 22℃ or 18℃ and were shifted to 25℃ as adults to avoid extreme ovarian atrophy. Three sets of 20 dissected ovaries for each genotype were homogenized in Tri-Reagent (Sigma-Aldrich) and RNA was extracted according to manufacturer instructions. 1 µg purified RNA was DNAse-treated with the DNA-free DNA removal kit (Thermo Fisher), and used as a template for cDNA synthesis with M-MLV Reverse Transcriptase and oligoDT primers (Promega). cDNA product was diluted 1:8, and then an additional 1:5-1:3125 for a standard curve, with experimental samples measured at 1:25.

Primers for qPCR are from Lama *et al.* [32] and include *P-*element splicing specific primers, as well as primers to *nanos*, *vasa* and *RpL32* (for normalization). qPCR reactions used the PowerUP SYBR Green Mastermix (Thermo Fisher) and were performed on an ABI thermocycler. Relative fold changes in *bruno1* heterozygotes were compared to *CyO/+* controls using the 2^-ΔΔCT^, calculated in Microsoft excel, with *RpL32* as a normalization control [78].

### Immunolabelling and ImmunoFISH

For lysotracker and spectrosome imaging in adult dysgenic females, 3-5 day old females were dissected in 1X PBS and incubated in LysoTracker (1:100, ThermoFisher) for 5 minutes with agitatioon. Ovaries were then washed once with 1X PBS and fixed in 4% paraformaldehyde in 1X PBS for 20 minutes. Washes were performed in 1X PBSTX (0.1% TritonX-100 in 1X PBS), and blocking was performed in 1X PBTA (1.5% BSA in 0.1% PBSTX) for the primary antibodies (listed below), and 1X PBTA supplemented with 5% goat serum for the secondary antibodies. Nuclei were stained by including DAPI (1:500) with the secondary antibodies.

For immuno-FISH of adult ovaries, ovaries of 3-5 day old females were dissected in 1X PBS, then immediately fixed in 4% formaldehyde in 0.3% PBSTX for 25 minutes with agitation. Samples were washed thrice in 0.3% PBSTX for 15 minutes each, then once in Wash Buffer A (Stellaris) for 5 minutes. Hybridization Buffer (Stellaris) containing probes and primary antibodies was added and incubated overnight at 37℃ with agitation. After removing the Hybridization Buffer, samples were washed twice for 30 minutes each in Wash Buffer A at 37℃. Secondary antibodies and DAPI were diluted in Wash Buffer A, then added to samples and incubated for 2 hours at room temperature. After removing the secondary/DAPI mixture, samples were washed in Wash Buffer B (Stellaris) for 5 minutes. Samples were mounted in VECTASHIELD (Vector Labs).

Larval ovaries were dissected and immunostained as in Maimon *et al. [79]*. LacZ staining of adult ovaries was as in [15]. Primary antibody sources and concentrations were as follows: rat anti-Vasa, 1:40 (DSHB, AB_760351), mouse anti-1B1 1:4 (DSHB, AB_760351), rabbit anti-Bru1 1:1000 (provided by Paul MacDonald [34]). *P-*element smFISH probes are as in Moon et. al [31]. All secondary antibodies were conjugated to Alexa fluorophores (488 anti-mouse, 568 anti-rat, 647 anti-rabbit, all 1:500),Thermo-Fisher). Confocal images were collected on an Olympus FV300 inverted confocal microscope using a 60X oil immersion lens (PLAPON60XOSC2; SUPER CORRECTED, N/A 1.4, WD 0.12 mm, BFP1).

### Quantification of Bruno1 binding motifs

We searched for known Bruno1 binding motifs [57,80] in *P*-element and *D. melanogaster* mRNA transcripts (dm6 [81]) using FIMO [82], with a significance threshold of 0.001. To compare *P-*element transcripts to host mRNA, we focused on 2-3Kb mRNAs which are comparable in size to *P-*element transcripts, as well as known Bruno1 targets expressed in germaria.

### Quantification of smFISH punctae

We quantified and localized the smFISH signal in adult germaria using a custom pipeline we developed in CellProfiler. Briefly, the pipeline 1) identified and measured smFISH spots and 2) segmented FISH spots between nuclear and cytoplasmic compartments. Raw fluorescent measurements were imported into R for further normalization, as well as comparison to negative control samples, lacking *P*-elements, to separate true smFISH punctae. To this end we focused on two features of true punctae which should be increased over the background signal: 1) the integrated fluorescent intensity and 2) the maximum fluorescent intensity. Because the probability distribution of both measurements contain a major peak corresponding to the background signal, we first normalized all measurements to the mean of the background peak in each sample (Figures S2, S4). Following this, we considered the distribution of normalized max intensity and integrated intensity values in negative controls to guide our signal from noise cutoff in experimental samples. We identified 95% and 99% percentiles for both normalized integrated and normalized maximum intensity values in negative controls and applied these two cutoffs together to experimental samples to yield a class of signal punctae with high values of both metrics (Figure S4).

Signal smFISH spots were then compared between *bru[B1]/+* heterozygotes and balancer control (CyO/+) siblings with regards to their density (per unit area in microns) and intensity. Our results were consistent for both the 95% and 99% cutoffs, indicating they were not highly dependent on thresholding.

### Calculation of Manders’ split coefficients

To quantify co-occurrence between Bruno1 and smFISH signal, we calculated Manders’ split coefficients [70] with MeasureColocalization in CellProfler. This was implemented in a pipeline that 1) masked signal outside of germaria, 2) segmented nuclei from cytoplasmic regions, and 3) thresholded Bruno1 and smFISH signal, retaining only pixels 4 standard deviations from the mean masked images.

To detect differences in Bruno1 protein abundance between *bru[B1]/+* heterozygotes and *CyO/+* controls, we first rescaled intensity in each image to range from 0 to 1 (based on the range of raw data values 0 to 0.0625), and segmented germaria as described previously. We then used MeasureObjectIntensity to estimate the unthresholded total intensity on the Bruno1 channel. Finally, we divided by the total size of the germaria object in pixels and then rescaled this value into square microns.

## DATA AVAILABILITY

All raw data, R code and cell profiler pipelines required to produce the analyses and graphs represented in this manuscript are available in the Texas Data Repository https://dataverse.tdl.org/dataverse/BrunoFunction/.

## ACKNOWLEDGEMENTS

This work was supported by R35GM138112 to E.S.K. We are grateful to Alexis Ramos for discussion of Cell Profiler, and the members of the Kelleher and Spletter labs for helpful discussion of this work.

## Notes

### Competing Interest Statement

The authors have declared no competing interest.

